# Determining the Effects of Baseline Cortisol on Developmental Cell Death by Targeted Inhibition of Nascent Glucocorticoid Synthesis

**DOI:** 10.64898/2026.12.17.774955

**Authors:** Ranya Ridha, S. Tristan Stoyanof, Michael Brooks, Chloe Hamilton, Ella Forsythe, Tanya Ridha, Chaitra Yarlagadda, Y. Albert Pan

**Affiliations:** Center for Neurobiology Research, Fralin Biomedical Research Institute at Virginia Tech Carilion, Virginia Tech, Roanoke, VA 24016, USA; Translational Biology, Medicine and Health Graduate Program, Virginia Tech, Roanoke, VA 24016, USA; Integrated Health Sciences and Research Program, Virginia Tech, Roanoke, VA 24016, USA; Department of Biomedical Sciences and Pathobiology, Virginia-Maryland College of Veterinary Medicine, Virginia Tech, Blacksburg, VA 24060, USA; Department of Psychiatry and Behavioral Medicine, Virginia Tech Carilion School of Medicine, Roanoke, VA 24016, USA

## Abstract

Glucocorticoids (cortisol or corticosterone) are the principal hormonal output of the neuroendocrine stress response pathway. Maintaining appropriate baseline glucocorticoid levels is critical for stress adaptation and reducing the risk of stress-related disorders. Baseline glucocorticoid levels are also important during development, but how glucocorticoid synthesis from the maturing stress response pathway affects brain development remains unclear. To address this, we developed a genetic approach, CRISPR-StAR, to inhibit nascent cortisol synthesis in zebrafish. Using embryonic CRISPR ribonucleoprotein injection, we knocked out the *star* gene, which encodes <u>S</u>teroidogenic <u>A</u>cute <u>R</u>egulatory protein (StAR), a rate-limiting enzyme for cortisol production. In CRISPR-injected larvae (*star*^*KO*^), zygotic cortisol levels are significantly reduced, and acute cortisol stress responses are eliminated. Using CRISPR-StAR, we investigated how baseline cortisol contributes to programmed cell death (PCD) in the brain, an integral process in neural circuit refinement. By mapping apoptotic cells across the brain, we found that reducing baseline cortisol levels in wild-type animals reduced PCD in the midbrain and hindbrain. Additionally, we used CRISPR-StAR to assess the impact of baseline cortisol in *Down syndrome cell adhesion molecule-like 1* (*dscaml1*) mutants, which have attenuated stress responses, elevated baseline cortisol, and reduced PCD. In *dscaml1* mutants, PCD is reduced in the diencephalon and midbrain, and reducing cortisol did not restore normal PCD or other neuronal phenotypes, indicating that *dscaml1* regulates neural development independently of its role in cortisol regulation. Together, these findings show that nascent cortisol synthesis and *dscaml1* promote PCD in distinct (but overlapping) brain regions and demonstrate the utility of CRISPR-StAR in defining the developmental roles of glucocorticoids in a model of developmental stress dysfunction.

## INTRODUCTION

The neuroendocrine stress response, mediated by the hypothalamic-pituitary-adrenal (HPA) axis in mammals and the hypothalamic-pituitary-interrenal (HPI) axis in teleosts, is an evolutionarily conserved adaptive process that helps animals respond to and adapt to environmental challenges (stressors) (Alsop and Vijayan, 2009a; Spencer and Deak, 2017). When exposed to stressors, stress-related neural inputs converge on corticotropin-releasing hormone (CRH)-expressing neurons in the hypothalamus, which stimulate the release of adrenocorticotropic hormone (ACTH) from the pituitary and ultimately the synthesis and circulation of glucocorticoid hormones (cortisol or corticosterone). Glucocorticoids (GCs) bind to the glucocorticoid and mineralocorticoid receptors (GR and MR), initiating cellular signaling and providing negative feedback.

Stress and GC signaling are closely linked yet have distinct roles beyond the HPA/HPI axis (MacDougall-Shackleton et al., 2019). Stress-related neural signaling activates several stress-responsive brain regions (e.g., amygdala, hippocampus), stimulates the release of neuropeptides that act within the brain (e.g., CRH, vasopressin), and triggers the release of non-glucocorticoid hormones (e.g., noradrenaline) (Joels and Baram, 2009). Whereas GCs can be elevated or depressed independently of acute stress, through circadian regulation, prescription of synthetic GCs, genetic conditions that affect hormone production, or psychiatric conditions (Timmermans et al., 2019).

In developing animals, stress and glucocorticoid signaling can both affect brain maturation and HPA/HPI axis function, which confers risks for stress-associated mental health disorders (McEwen, 2003; van Bodegom et al., 2017; Welberg and Seckl, 2001). Early-life stress exposure leads to developmental reprogramming of neurons and neural circuits involved in stress regulation (Bolton et al., 2019), which can change baseline or stress-induced GC levels. GCs also strongly affect brain development, including brain structure, neuronal morphology, synaptic plasticity, cell death, and stress-axis function (Choi et al., 2024; Gould et al., 1991; Nesan and Vijayan, 2016; Noguchi et al., 2008). As such, it is critical to understand the respective effects of stress and glucocorticoid exposure in the developmental context.

Experimentally, the contributions of endogenous GCs can be tested by inhibiting GC production. In rodents, this is done by surgically removing the adrenal gland, which eliminates both baseline and stress-induced GCs, as well as other adrenal hormones such as epinephrine (Spencer and Deak, 2017). However, this procedure is not feasible in embryos or very young animals, nor in species where steroidogenic cells are dispersed within the kidney, such as amphibians or teleosts (Alsop and Vijayan, 2009a). Pharmacological inhibition of GC synthesis with metyrapone has also been used to eliminate stress-induced GC elevation but does not affect baseline levels (Faught and Vijayan, 2022; Spencer and Deak, 2017). In zebrafish, a chemogenetic approach using the nitroreductase-metronidazole system enables selective ablation of steroidogenic cells (Gutierrez-Triana et al., 2015). However, metronidazole is cytotoxic and causes off-target effects on pituitary and interrenal cells (Mathias et al., 2014). Additionally, the nitroreductase-metronidazole system requires importing and crossing a transgenic line, which could be costly and time-consuming. Thus, rapid, specific, non-invasive methods are still needed to examine the roles of baseline GCs in developing animals.

To address this need, we developed a CRISPR-Cas9-based method to block zygotic GC (cortisol) synthesis in zebrafish, a model organism widely used in stress and neuroendocrinological research for its small size, optical translucency, and conserved stress axis (Alsop and Vijayan, 2009a; Swaminathan et al., 2023; Vom Berg-Maurer et al., 2016). We targeted the <u>S</u>teroidogenic <u>A</u>cute <u>R</u>egulatory protein (StAR, encoded by *star* in zebrafish), which regulates cholesterol transport across mitochondrial membranes, a rate-limiting step in steroid hormone synthesis (Bacila et al., 2021). In prepubescent zebrafish larvae (<4-5 weeks), *star* is predominantly expressed in interrenal cells (To et al., 2007), which mainly produce GCs, and not other steroid hormones, such as mineralocorticoids or androgens (Eachus et al., 2024).

In this study, we verified that embryonic injection of *star*-targeting CRISPR (referred to hereafter as CRISPR-StAR) efficiently inactivates the *star* gene, substantially reduces baseline cortisol levels, and eliminates stress-induced cortisol increases. Using CRISPR-StAR, we determined whether baseline cortisol levels affected programmed cell death (PCD), a process that plays a critical role in shaping neural circuit development (Yamaguchi and Miura, 2015). We then examined how cortisol affects the maturation of CRH-expressing neurons in the neurosecretory preoptic area (NPO), the central regulators of the HPI axis (Herget et al., 2014). We mapped apoptotic cells across the whole brain and found that baseline cortisol synthesis is necessary to promote PCD. We also found that in *Down syndrome cell adhesion molecule-like 1* (*dscaml1*) mutant animals, which have elevated baseline cortisol and impaired stress-induced cortisol response (Ma et al., 2023), reducing baseline cortisol levels with CRISPR-StAR did not rescue the cell death and CRH neuron phenotypes. These findings validate the CRISPR-StAR approach as a tool for determining glucocorticoid contributions during development and reveal novel roles for baseline cortisol synthesis in brain development.

## MATERIALS AND METHODS

### Zebrafish Lines and Husbandry

Zebrafish (all ages) were raised under a 14/10 light/dark cycle. Embryos and larvae were raised in E3 buffer at 28.5°C (Nüsslein-Volhard et al., 2002). As laboratory zebrafish remain sexually undifferentiated until two weeks of age, sex was not a relevant variable for the stages used in this study (0-6 dpf) (Maack and Segner, 2003; Wilson et al., 2014). All procedures were approved by the Institutional Animal Care and Use Committee at Virginia Tech. All animals are AB background, with stock fish obtained from the Zebrafish International Resource Center (ZIRC). The *dscaml1*^*vt1*^ loss-of-function allele has been described previously (Ma et al., 2020).

### Hormone Extraction and Quantification

A detailed protocol for hormone extraction is provided in the supplementary data (Supplementary file 1). Briefly, baseline (unstressed) samples were collected between 14:00 and 16:00. For stress-induced cortisol measurements, larvae were exposed to stressors at 14:00. Stirring stress was induced by placing the dish containing the larvae on an orbital shaker at 70 rpm for 20 minutes. For hyperosmotic stress, 6 mL of 1.25 M NaCl was added to 24 mL of E3 medium to reach a final concentration of 250 mM for 20 min (Yeh et al., 2013).

For the cortisol measurements shown in Figure 1F, pools of 10 5 dpf larvae were flash-frozen at −80 °C and homogenized for 5 min in PBS on ice. For cortisol measurements in wild-type and *dscaml1* mutant larvae (Fig. 2C), individual 6 dpf larvae were flash-frozen and homogenized. Hormones were extracted from homogenates with ethyl acetate and reconstituted in the assay buffers provided with the ELISA kits. The same extraction procedures were used to quantify cortisol, estradiol, and 11-ketotestosterone.

**Figure 1.**
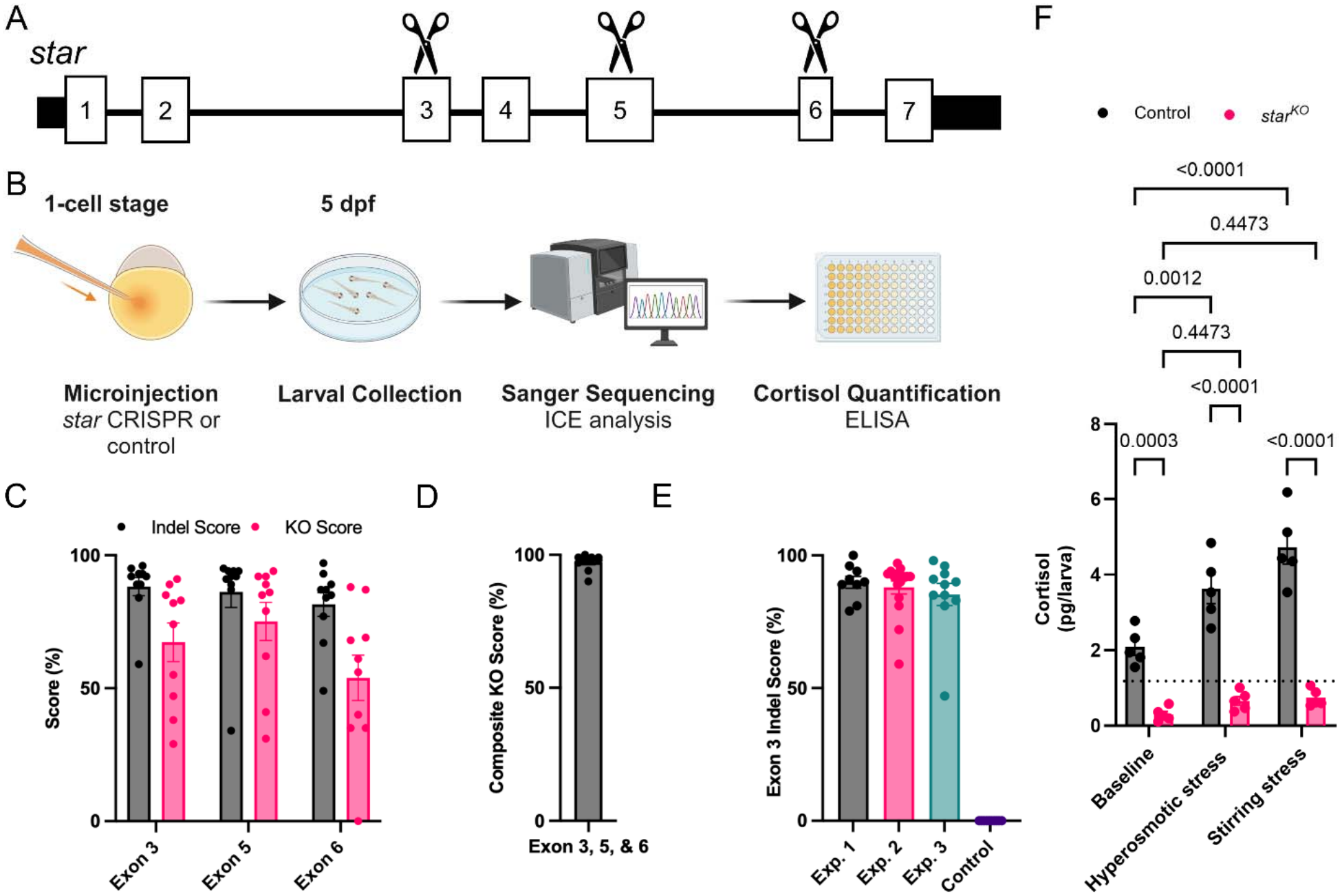
CRISPR-StAR reduces cortisol levels in larval zebrafish under both baseline and stress-induced conditions. (A) Schematic of the *star* gene showing the locations of exons 3, 5, and 6, with scissors indicating the CRISPR target sites. (B) Workflow for validating CRISPR efficiency and cortisol reduction. CRISPR and control injections were done at the 1-cell stage, followed by collection at 5 days post-fertilization (dpf). Next, Sanger sequencing and ICE analysis are performed, followed by ELISA-based cortisol quantification. (C) Assessment of editing efficiency across two experiments, shown by the Indel score (%) (gray) and the knockout (KO) score (%) (pink) after ICE analysis of the three exons. Each dot represents an individual fish. (D) Composite knockout score for exons 3, 5, and 6 combined. Each dot represents an individual fish. (E) Editing efficiency and consistency across three experiments and an injection control group. Each dot represents an individual fish. (F) Cortisol quantification (pg/larva) at 5 dpf under baseline and stress-induced conditions (hyperosmotic and stirring) in control (gray) and *star*^*KO*^ (pink) fish, with a dotted line for the assay’s detection limit of 1.1785 pg/larva. Each dot represents 10 fish per sample (n=5). Cortisol data were analyzed using two-way ANOVA followed by Holm-Šídák multiple comparisons.

**Figure 2.**
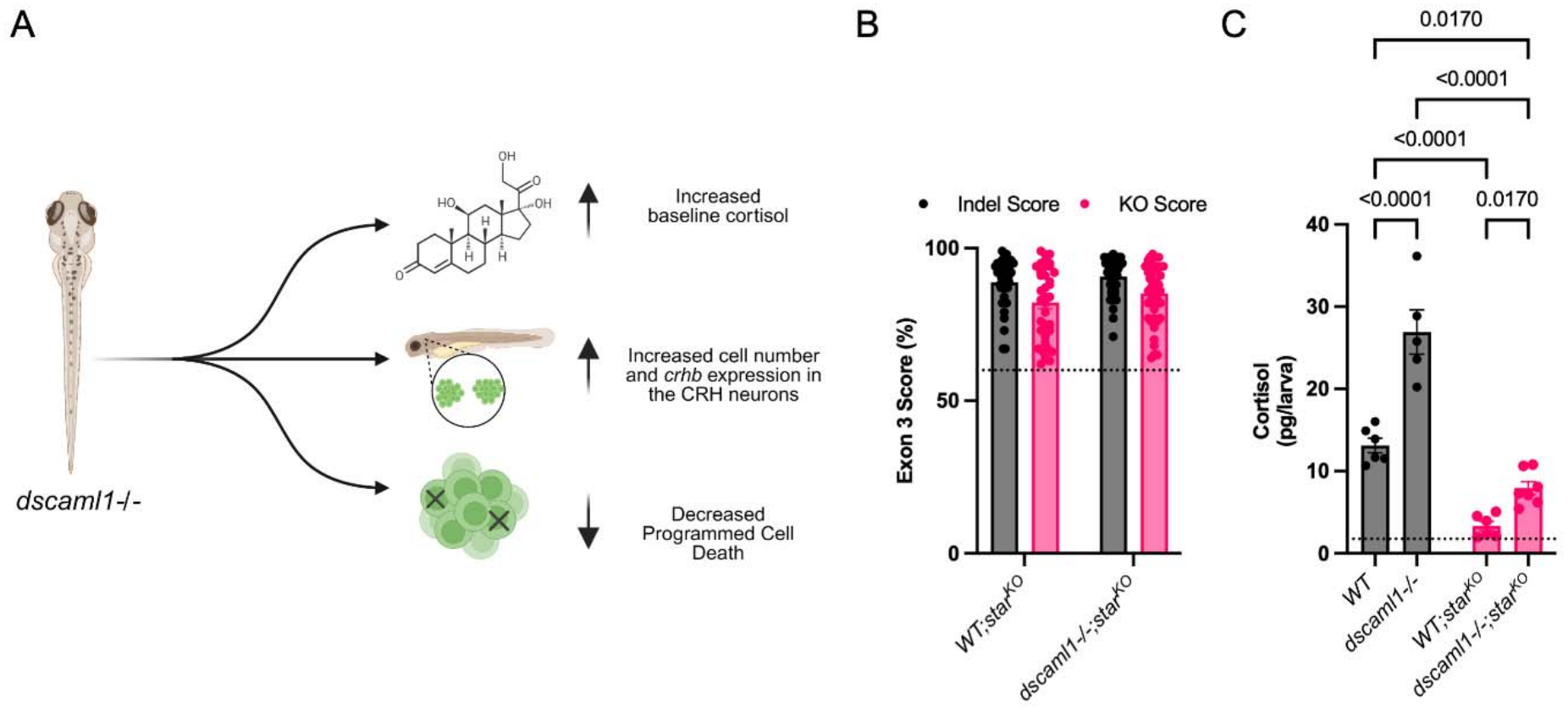
CRISPR-StAR reduces elevated cortisol levels in dscaml1 mutants. (A) Summary of the three main phenotypes observed in *dscaml1* mutants: elevated baseline cortisol, increased CRH neuron number and *crhb* expression, and reduced PCD. (B) Exon 3 indel score (gray) and KO score (pink) in wild-type (*WT*) and *dscaml1-/-* larvae. Each dot represents an individual larva, and the dotted line indicates the KO score cutoff (≥60%) used to select larvae for cortisol quantification. (C) Cortisol quantification of *WT* (n = 6, gray), *dscaml1-/-* (n = 5, gray), *WT;star*^*KO*^(n = 6, pink), and *dscaml1-/-;star*^*KO*^ (n = 7, pink). The dotted line indicates the assay’s limit of detection (1.75389 pg/larva). Each dot represents a pool of 6 larvae. Statistical analysis was performed using two-way ANOVA with a Hom-Šídák’s multiple-comparisons test for cortisol quantification.

Commercial kits were used to measure hormone levels: baseline and stress-induced cortisol (Fig. 1F) (K003-H1, Arbor Assays), wild-type and *dscaml1* mutant larvae cortisol (Fig. 2C) (500360, Cayman Chemical), estradiol (501890, Cayman Chemical), and 11-ketotestosterone (582751, Cayman Chemical). Sample plates were read using a microplate reader (FilterMax F3; Molecular Devices). Per-larva hormone levels (pg/larva) were calculated by multiplying the measured hormone concentration (pg/mL) by the reconstitution volume and dividing by the number of larvae.

### CRISPR-mediated star KO (CRISPR-StAR)

To disrupt *star* function in zebrafish, we followed the single-gene V.3 protocol described by Kroll et al. (Kroll et al., 2021; Kroll, 2022). Three single guide RNAs (sgRNAs) targeting exons 3, 5, and 6 of *star* were designed using CHOPCHOP (Labun et al., 2019), and all CRISPR reagents (crRNA, tracrRNA, sgRNA, Alt-R Cas9 V3) were purchased from a commercial vendor (Integrated DNA Technologies). sgRNAs targeting the fluorescent protein *mCherry* or *star* crRNA (no tracrRNA) were used as controls. The three *star*-targeting ribonucleoprotein mixtures were pooled and diluted two-fold before injection. The sgRNA and primer sequences are in Table 1. After injection, embryos were maintained under standard conditions until collection at 5 and 6 dpf. Detailed protocol for CRISPR injection and PCR validation is described in supplementary data (Supplementary file 2).

**Table 1.**
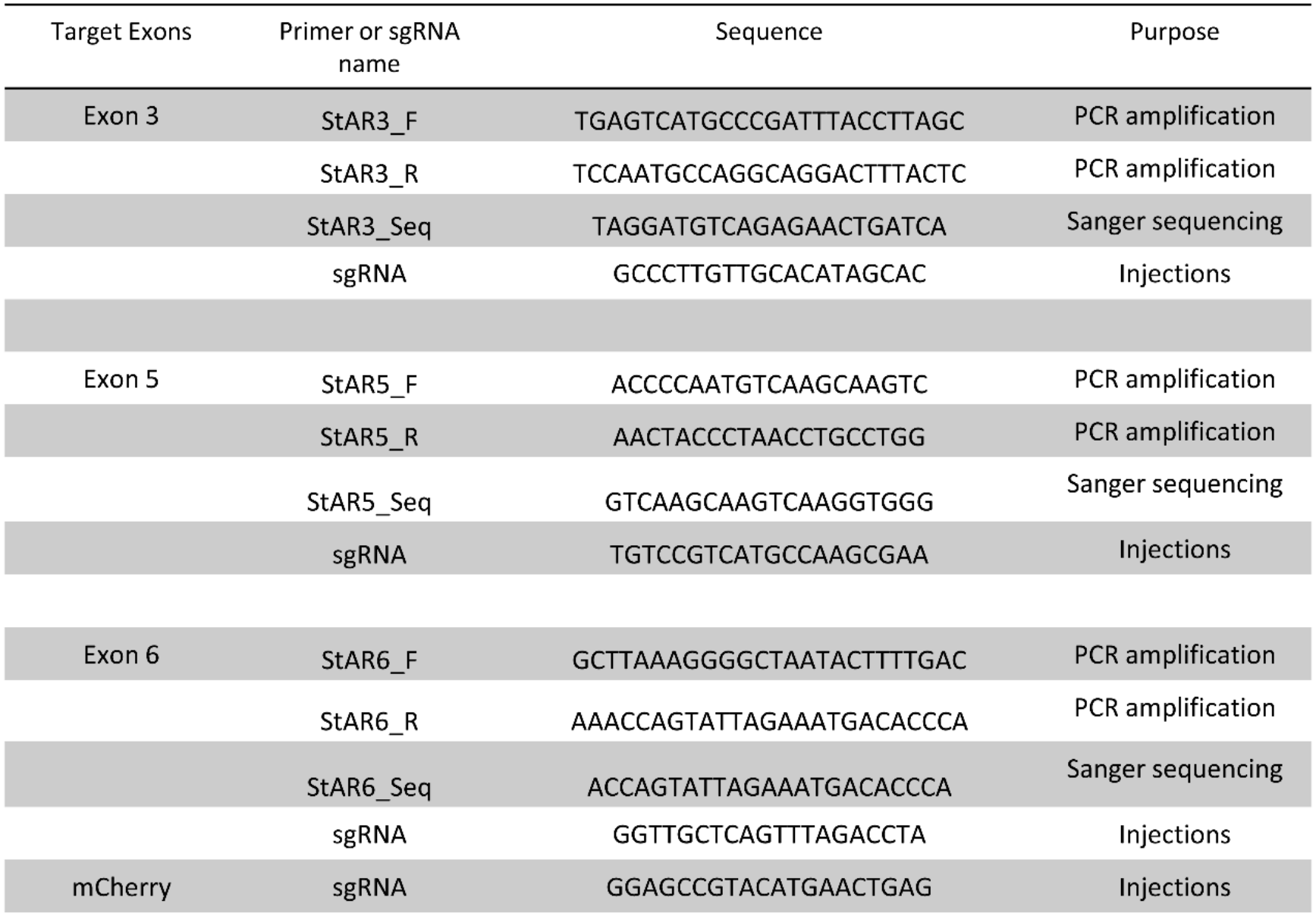
sgRNA and primer sequences for CRISPR injection, genotyping, and sequencing of the zebrafish *star* gene.

CRISPR editing efficiency was analyzed using the online Inference of CRISPR Edits (ICE) tool (https://ice.editco.bio/) (Hsiau et al., 2019). To validate *star* targeting efficiency, genomic DNA was prepared from single-larva homogenates using the HotShot method (Meeker et al., 2007); the regions flanking the sgRNA target sites were PCR-amplified, sequenced, and analyzed using the ICE tool. ICE uses sequencing data to estimate the percentage of insertions or deletions (indel score) and the likelihood that the mutation is a functional gene knockout (frameshift or stop mutation; KO score). The composite KO score is defined as the likelihood that at least one target site generates a functional gene knockout, calculated using the following equation:

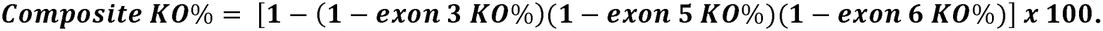

Overall, all three targeted exons exhibited an average indel score greater than 80% across injection experiments. Indel scores were similar across all target sites; thus, the exon 3 indel score was used as the readout for overall editing efficiency. For the application of CRISPR-StAR on *dscaml1* mutants (Fig. 2-4), each larva with an editing efficiency of ≥85% and KO score of ≥60% was used.

### Fluorescent in situ hybridization and immunohistochemistry

5 dpf larvae were used for whole-mount <u>f</u>luorescent *<u>i</u>n <u>s</u>itu* <u>h</u>ybridization (FISH) and immunohistochemistry. FISH for *crhb* was performed using protocols described previously (Pan et al., 2012). Probes were synthesized by *in vitro* transcription using the DIG RNA Labeling Mix (11277073910, Roche). DIG-labeled probes were detected with anti-DIG-POD Fab fragments (11207733910, Roche) and Cy3 TSA-plus Reagent (NEL744001KT, Akoya Biosciences). Immunohistochemistry was performed as described previously (Ma et al., 2019). Activated caspase 3 was detected using the Rabbit anti-activated caspase 3 antibody (570524, RRID: AB_3661884, BD Pharmingen). ERK1/2 was stained with mouse anti-ERK1/2 (4696S; Cell Signaling Technology). Primary antibodies were stained with Alexa dye-conjugated secondary antibodies (Thermo Fisher Scientific). All FISH and immunohistochemistry samples were mounted in 1.5% low-melt agarose in glass-bottomed Petri dishes (P50G-1.5-14-F; MatTek) and imaged using a Nikon A1 upright confocal microscope.

### Whole-brain mapping and quantification of apoptotic cells

To perform whole-brain mapping and quantification of apoptotic cells, confocal image stacks were registered to the Z-Brain reference brain using the Computational Morphometry Toolkit (CMTK) (Randlett et al., 2015). After morphing, image stacks were processed and segmented using custom macros in Fiji (see Supplementary file 3 and Supplementary file 4). In brief, individual stacks were subtracted by a median-filtered version of themselves, which removed background labeling. Then, 3D Object Counter in Fiji was used to segment cells labeled by anti-activated caspase (AC3). For brain mapping and regional analysis, the “ZBrainAnalysisOfMAPMaps” script from Z-Brain was run in “sum” mode to measure the sum pixel intensity in each brain region, as described previously (Ma et al., 2019) (see Supplementary file 3 and Supplementary file 4).

### Image Processing and Statistical Analyses

Images were processed using Fiji, an open-source image-processing software (Schindelin et al., 2012). For FISH images, the center of each cell was manually tagged using the ROI Manager tool. The cell number equals the number of ROIs in each animal. Signal intensity per cell was defined as the median signal intensity across all ROIs in a given animal.

Statistical analyses were done using GraphPad Prism (Version 11). The specific statistical tests are described in the results section. The Holm-Sidak post-hoc test was used to correct for multiple comparisons, and adjusted p-values are shown. All values are expressed as mean ± standard error, unless otherwise noted. Statistical tests were considered significant when *p<*0.05.

## RESULTS

### Robust star gene editing with CRISPR injection

To disrupt *star* function in zebrafish, we used the triple sgRNA targeting method that allows highly efficient gene disruption in injected (F0) animals (Kroll et al., 2021; Kroll, 2022). We targeted exons 3, 5, and 6 of the *star* gene using CRISPR-Cas9 with single-guide RNAs (sgRNAs) (Figure 1A). Domain analysis of the StAR protein (NP_571738.1, NCBI) using InterPro shows a conserved cholesterol-binding StAR-related lipid transfer (START) domain (amino acids 90-270) (Blum et al., 2026; Tugaeva and Sluchanko, 2019). The exon 3 sgRNA targets amino acid 71, upstream of the START domain. sgRNAs for exons 5 and 6 target conserved amino acids within the START domain (amino acids 190 and 245, respectively). Therefore, truncating mutations (frameshift or stop mutations) or large insertions or deletions (indels) at any of the three target sites are expected to disrupt StAR function and impair cortisol production.

To assess CRISPR targeting efficiency, we used the Inference of CRISPR Edits (ICE) method (Hsiau et al., 2019). The online ICE tool analyzes chromatogram data from Sanger sequencing to compute the percentage of genomic DNA with indels (indel score) and the likelihood that the mutation results in a functional gene knockout (frameshift or indel >21 bp; KO score). We randomly selected a subset of *star* CRISPR-injected fish and performed Sanger sequencing followed by ICE analysis on all targeted exons in two independent experiments (Fig. 1C). Overall, the indel scores were high across target sites (>80%), and the corresponding mean KO scores were between 53.9% and 75.1%. The cumulative effects of all three targeting sites, calculated as the composite KO score (see Materials and Methods), had a mean of 97.2% (Figure 1D), reflecting high predicted disruption of *star*. Because indel scores were generally similar and consistent across all target sites, we used the exon 3 indel score as the indicator of editing efficiency.

To test whether CRISPR targeting is consistent across injection experiments, we determined the exon 3 indel score from three separate experiments. We found that the editing efficiency consistently remained above 85% across all experiments (Figure 1E). In control larvae (*star* crRNA without tracrRNA), there was no detectable editing at exon 3 (ICE score = 0%). These results demonstrate that CRISPR-StAR is effective and reproducible.

### CRISPR-StAR reduces nascent cortisol production and eliminates the stress-induced increase in cortisol

To determine whether CRISPR-StAR reduces cortisol production, we measured cortisol levels in zebrafish larvae under three conditions: baseline (no stress), hyperosmotic stress, and stirring stress (see Materials and Methods). Sample collection was done between 14:00 and 16:00 to control for circadian variations in cortisol. As expected, *star*^*KO*^ larvae exhibited significantly reduced cortisol levels compared with control groups across all conditions (Figure 1F). Two-way ANOVA revealed significant effects of both *star*^*KO*^ (*p<*0.0001) and stress conditions (*p<*0.0001), as well as a significant interaction (*p*=0.0015). No significant differences were observed between baseline and stressed conditions in *star*^*KO*^ animals, indicating a lack of stress-induced cortisol response. These findings demonstrate that CRISPR-StAR effectively reduces cortisol both at baseline and in response to stress. Furthermore, the female and male sex hormones, estradiol and 11-ketotestosterone, were undetectable in both control and *star*^*KO*^ animals (data not shown), consistent with the fact that gonads are not yet formed at larval stages (Maack and Segner, 2003; Tokarz et al., 2015). Together, these results demonstrate that CRISPR-StAR is an effective tool for inhibiting cortisol synthesis in developing zebrafish.

### Elevated baseline cortisol in dscaml1 mutants is reduced by CRISPR-StAR

In previous work, we found that the neuronal homophilic cell-adhesion molecule DSCAML1 (encoded by *dscaml1*) is required for the development and function of the HPI axis (Ma et al., 2023). In *dscaml1* mutant zebrafish (*dscaml1-/-*), baseline cortisol is substantially elevated, and the stress-induced cortisol response is attenuated. Concomitantly, *dscaml1-/-* animals also exhibited neurodevelopmental phenotypes, including reduced PCD, increased CRH neuron cell number, and elevated *crhb* (the gene encoding CRH) expression (Figure 2A). As GCs are known to regulate cell death during development (Gould et al., 1997; Gould et al., 1991; Sloviter et al., 1993), it remains unresolved whether the neurodevelopmental phenotypes observed in *dscaml1* mutants were caused by elevated baseline cortisol or by the cellular functions of DSCAML1 (e.g., cell adhesion-based signaling).

To address this question, we tested whether CRISPR-StAR can lower baseline cortisol in *dscaml1* mutant animals. CRISPR injection was performed in embryos from *dscaml1+/-* incrosses. Individual 6 dpf larvae were homogenized, and PCR genotyping was performed to identify wild-type (*WT*) and *dscaml1-/-* animals. For the CRISPR-StAR groups (*WT* and *dscaml1-/-*), each animal was further analyzed with ICE for Exon 3. Those with KO scores ≥60% (average indel score 88.8% for *WT* and 90.7% for *dscaml1-/-*) were pooled for cortisol extraction and ELISA quantification (6 animals per pool, 5-7 pools per group) (Fig. 2B).

As expected, CRISPR-StAR effectively reduced baseline cortisol in both WT and *dscaml1-/-* animals (Fig. 2C). Two-way ANOVA found significant effects for both *dscaml1* genotype (*p<*0.0001) and *star*^*KO*^ (*p<*0.0001). The effect of *star*^*KO*^ is more pronounced in *dscaml1*-/- larvae (interaction *p=0*.*0022*), likely due to the higher baseline cortisol in these animals. Cortisol levels in *WT;star* ^*KO*^ larvae (3.3 pg/larva) were 4-fold lower than those in *WT* (13.1 pg/larva). Cortisol levels in *dscaml1-/-;star*^*KO*^ larvae (7.9 pg/larva) were 3-fold lower than in *dscaml1*-/- larvae (26.9 pg/larva). We also observed a significant difference in cortisol between WT and dscaml1-/- animals, consistent with our previous findings (Ma et al., 2023). There are also smaller but significant differences between WT and *dscaml1-/-* ;*star*^*KO*^ animals as well as between *WT;star*^*KO*^ and *dscaml1-/-;star*^*KO*^. Altogether, these results show that CRISPR-StAR significantly reduces cortisol levels in both *dscaml1-/-* and *WT* larvae.

### Cortisol and dscaml1 have distinct PCD-promoting activities in the brain

PCD is required to prune excess cells and refine neural circuits during brain development (Yamaguchi and Miura, 2015). Loss-of-function mutations in zebrafish and mouse *dscaml1*/*Dscaml1* both result in reduced PCD, but the underlying mechanisms remain unknown (Garrett et al., 2016; Ma et al., 2023). If elevated baseline cortisol in *dscaml1* mediates the reduction in PCD, reducing baseline cortisol in *dscaml1*-/- larvae should restore PCD to normal levels.

To test this possibility, whole-brain immunohistochemistry with brain-wide mapping of apoptotic cells was used to determine the effects of baseline cortisol and *dscaml1* on PCD (Fig. 3A; see Materials and Methods). We applied CRISPR-StAR as described in the previous section and used *star*^*KO*^ animals with a KO score ≥60%. Then, we performed whole-mount immunohistochemistry on 5 dpf larvae using an antibody against activated caspase-3 (AC3) to label apoptotic cells. After confocal imaging, image stacks from individual fish were registered to the Z-Brain standard reference brain using CMTK, and AC3+ cells were segmented and counted using the MAPmapping MATLAB script (Randlett et al., 2015). For visualization, we overlaid segmented AC3+ cells from six larvae per experimental group with a neuronal nuclei (HuC:H2B-RFP) reference brain (Fig. 3B).

**Figure 3.**
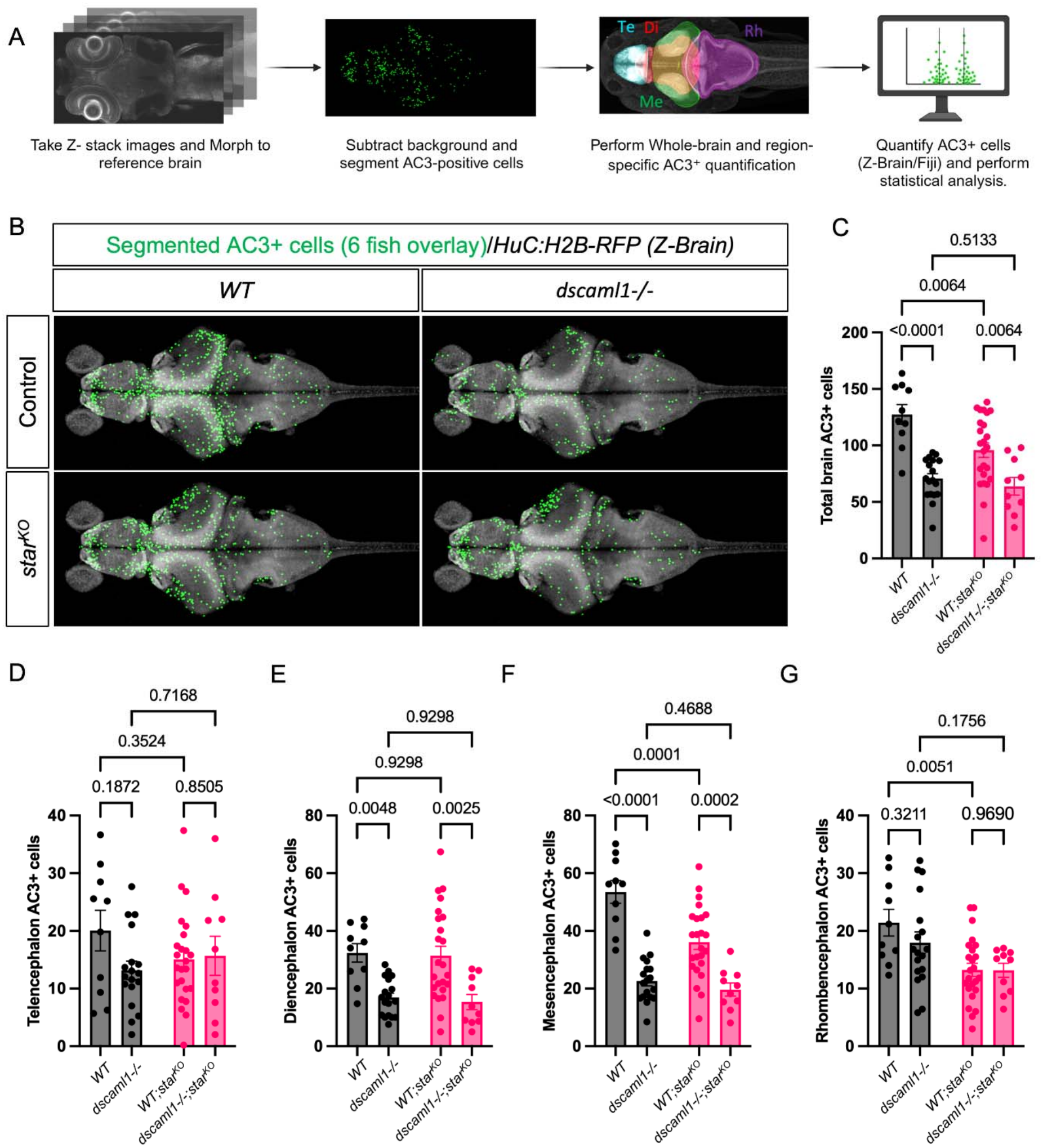
Effects of cortisol reduction on PCD in wild-type and dscaml1-/- zebrafish. (A) Workflow for whole-brain mapping of apoptotic cells. Image stacks of fish immunostained with anti-activated caspase-3 (AC3) were registered to a reference brain, followed by background removal and segmentation. After segmentation, AC3 is quantified for both the whole brain and specific brain regions, followed by statistical analysis. Te: telencephalon, Di: diencephalon, Me: mesencephalon, Rh: rhombencephalon. (B) Segmented AC3+ cells (green dots, overlay of six larvae) are shown on top of a reference *HuC:H2B-RFP* brain. The images show experimental groups: top left shows wild-type (*WT*) controls; bottom left shows *WT* with *star*^*KO*^; top right shows the *dscaml1-/-* in control; and bottom right shows *dscaml1-/-* with *star*^*KO*^. (C) Total AC3+ cells for the whole brain in the control (gray) and *star*^*KO*^ groups (pink). (D-G) AC+ cell quantification of specific brain regions, including the telencephalon and diencephalon (forebrain), mesencephalon (midbrain), and rhombencephalon (hindbrain). Statistical significance was determined using a two-way ANOVA followed by Hom-Šídák’s multiple-comparisons test.

When all AC3+ cells in the brain were counted, we found that both *dscaml1*-/- and CRISPR-StAR reduced PCD in the brain (Fig. 3B, C). Two-way ANOVA showed significant effects of both *dscaml1* genotype (*p<*0.0001) and *star*^*KO*^ (*p<*0.01), with no significant interaction (*p*=0.0926). PCD was higher in WT control larvae than in *dscaml1-/-* control larvae, consistent with previous findings (Ma et al., 2023). PCD did not differ significantly between dscaml1-/- and *dscaml1-/-;star*^*KO*^ animals, indicating that reducing cortisol does not rescue the PCD phenotype in *dscaml1* mutants. Additionally, *WT;star*^*KO*^ larvae had lower PCD than *WT* animals, suggesting that baseline cortisol likely promotes normal PCD in the brain.

To test whether *dscaml1* and baseline cortisol promote PCD in distinct brain regions, we grouped AC3+ cells into four major brain divisions: the telencephalon, diencephalon, mesencephalon, and rhombencephalon (Fig. 3D-G). Two-way ANOVA showed that *dscaml1* significantly affected PCD in the diencephalon and mesencephalon, whereas *star*^*KO*^ affected PCD in the mesencephalon and rhombencephalon. A significant interaction between *dscaml1* and CRISPR-StAR was found in the mesencephalon. No significant effect was observed in the telencephalon. Pairwise comparisons between *dscaml1*-/- and *dscaml1-/- ;star*^*KO*^ groups showed no significant difference in either total or region-specific PCD, indicating that reducing cortisol does not affect PCD in *dscaml1* mutant animals.

Together, these results showed that *dscaml1* does not promote PCD through cortisol elevation. Instead, *dscaml1* and baseline cortisol act to promote PCD in distinct (but overlapping) brain regions, potentially through independent downstream molecular pathways (Sachse et al., 2019; Timmermans et al., 2019).

### Reducing baseline cortisol in dscaml1 mutants increases CRH neuron number without altering crhb expression

In zebrafish, CRH neurons in the diencephalic neurosecretory preoptic area (NPO) regulate the activity of the HPI axis (Herget et al., 2014; Vom Berg-Maurer et al., 2016) (Fig. 4A). In *dscaml1*-/- animals, CRH neurons become more numerous and have higher levels of *crhb* expression. To test how baseline cortisol levels affect the development of CRH neurons in the NPO, we used CRISPR-StAR to reduce cortisol synthesis in both WT and *dscaml1*-/- animals.

**Figure 4.**
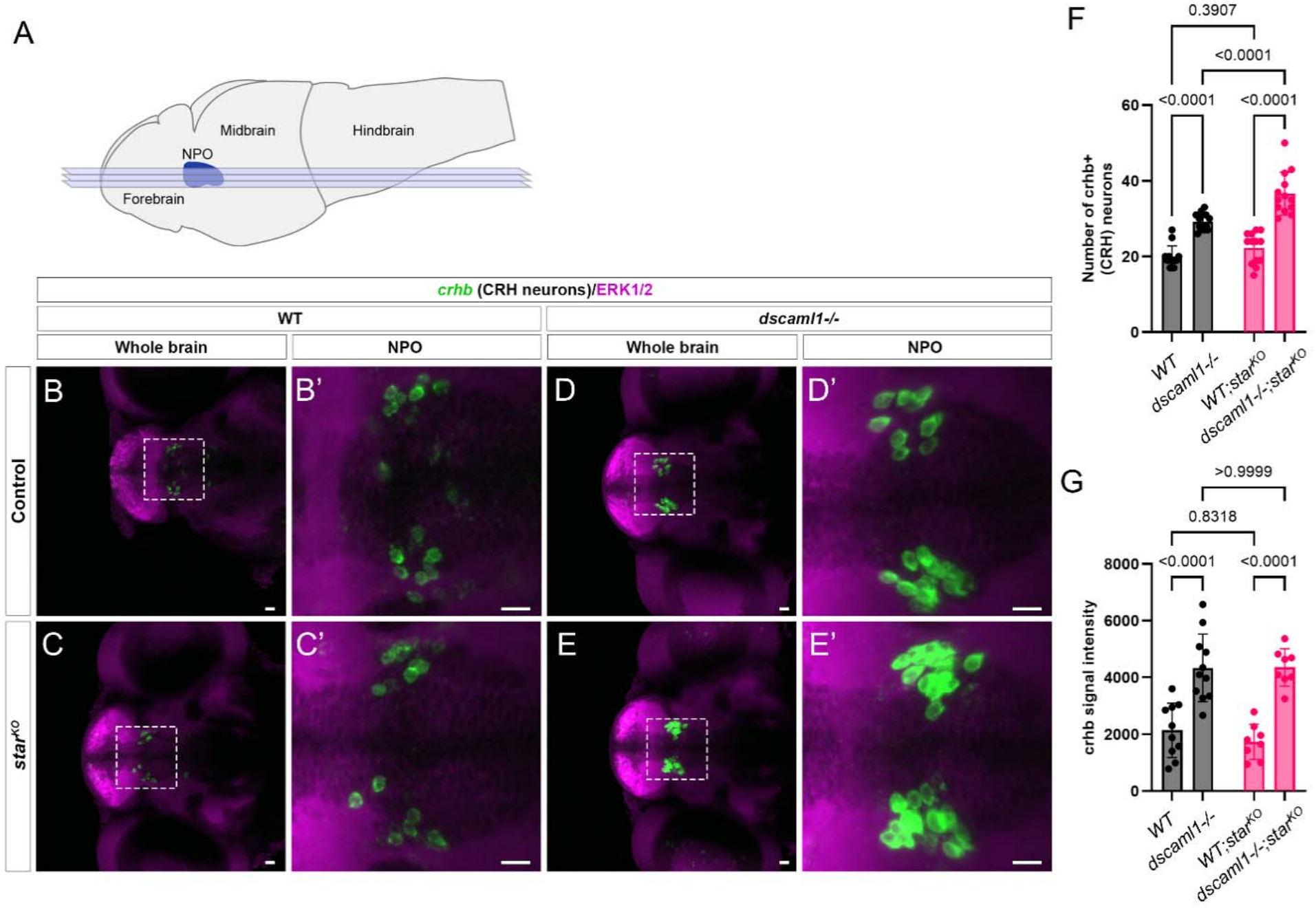
CRISPR-StAR-mediated cortisol reduction does not rescue CRH neuron phenotypes in dscaml1 mutants. (A) Lateral view of the larval zebrafish brain, with rostral to the left. The NPO is highlighted in blue; light blue lines mark imaging planes used to analyze NPO CRH neurons. (B–E) *In situ* hybridization images showing *crhb* FISH (green) and anti-ERK1/2 counterstaining (magenta). Whole-brain views and enlarged NPO images are shown for (B, B’) *WT*, (C, C’) *WT*;*star*^*KO*^, (D, D’) *dscaml1-/-*, and (E, E’) *dscaml1-/-;star*^KO^. (F, G) Number of CRH neurons and *crhb*+ neurons in *WT* (gray), *dscaml1-/-* (gray), *WT;star*^*KO*^(pink), and *dscaml1-/-;star*^*KO*^ (pink). (G) *crhb* signal intensity. Statistical significance was assessed using two-way ANOVA followed by Hom-Šídák’s multiple-comparisons test. Scale bars are 20 μm.

To label CRH neurons, we used fluorescent *in situ* hybridization (FISH) to label *crhb+* (CRH) neurons in the NPO and quantified the number of CRH neurons and their *crhb* expression (Fig. 4B-G). Two-way ANOVA analysis found that both *dscaml1* (*p<*0.0001) and *star*^*KO*^ (*p<*0.0001) significantly affected CRH neuron number, with a significant interaction (*p*=0.0265). *dscaml1*-/- control animals had significantly more CRH neurons, compared to WT control animals, consistent with previous findings (Fig. 4B, B’, D, D’, F). This difference between WT and *dscaml1*-/- animals persists in *star*^*KO*^ (Fig. 4C, C’, E, E’, F). Interestingly, comparing WT control and *WT;star*^*KO*^ animals and *dscaml1*-/- control and *dscaml1-/-;star*^*KO*^ animals showed that *star*^*KO*^ only increases CRH neuron numbers in *dscaml1*-/- animals, suggesting that the elevated cortisol levels in *dscaml1*-/- animals act to reduce CRH neuron number. For *crhb* expression (Fig. 4G), we found that *dscaml1-/-* significantly increased *crhb* expression, regardless of whether cortisol levels are reduced by *star*^*KO*^. *star*^*KO*^ also did not affect *crhb* expression in WT animals, suggesting that baseline cortisol does not inhibit *crhb* expression.

These results show that CRISPR-StAR does not influence CRH neuron number in wild-type animals, consistent with the finding that baseline cortisol does not affect PCD in the diencephalon, where CRH neurons are located. However, reducing cortisol in *dscaml1* mutants increased the number of CRH neurons. This suggests that elevated cortisol may promote CRH neuron cell death in these mutants.

## DISCUSSION

Overall, our findings validated a new CRISPR-based approach, CRISPR-StAR, to reduce zygotic GC synthesis in a developing vertebrate. The CRISPR-StAR method does not require chemical treatment, surgery, or genetic/mutant lines, making it easy to apply to existing genetic and behavioral paradigms. Using this method, we found that zygotic GC is necessary to promote normal PCD in a brain region-specific manner. We also showed that GC reduction in *dscaml1* mutants does not rescue the PCD and CRH neuron phenotypes, indicating that *dscaml1* regulates PCD and CRH neuron development independently of GC signaling (Fig. 5).

**Figure 5.**
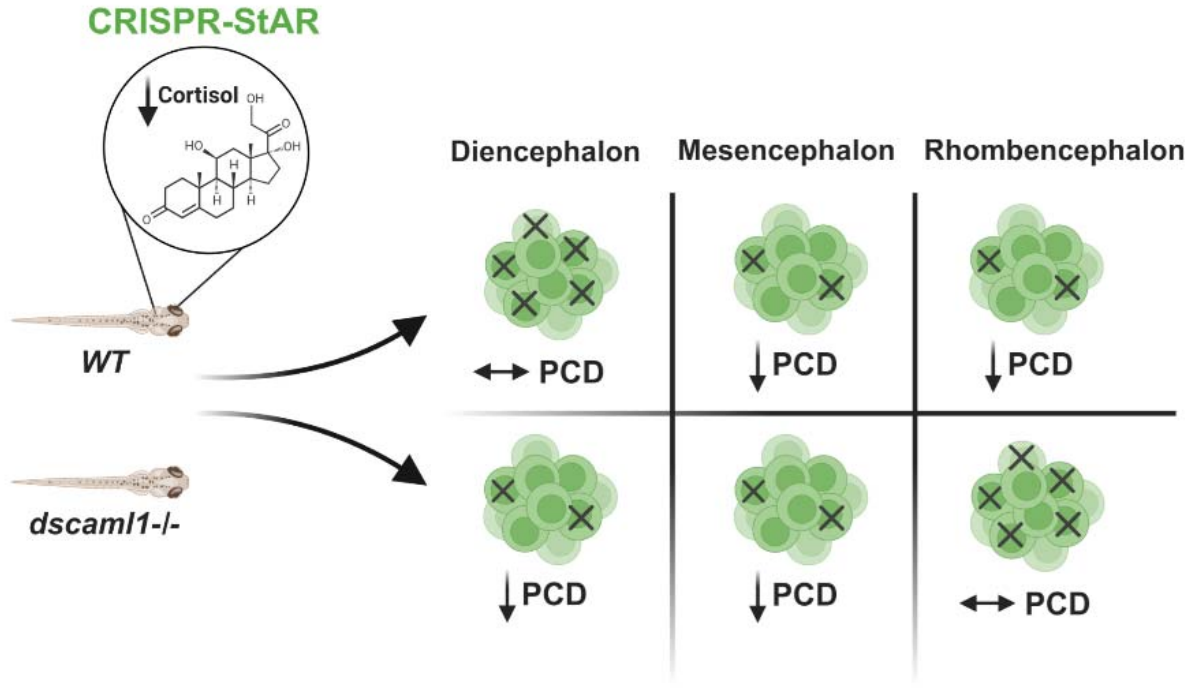
Distinct region-specific effects on PCD by cortisol reduction and dscaml1 mutation. CRISPR-StAR-mediated cortisol reduction results in decreased PCD in the mesencephalon and rhombencephalon. In contrast, loss of DSCSAML1 function in *dscaml1-/-* larvae caused reduced PCD in the diencephalon and mesencephalon. Together, these results show that baseline cortisol and DSCAML1 both promote PCD, but in different brain regions.

### Reducing cortisol with CRISPR-StAR

To validate CRISPR-StAR, we showed that *star* is efficiently knocked out by CRISPR (>95% composite KO rate) and cortisol is significantly reduced in *star*^*KO*^ animals. While StAR is also involved in the synthesis of sex hormones in adult zebrafish (Shang et al., 2019), sex hormones in larval zebrafish were very low and undetectable in either control or *star*^*KO*^ animals. These findings are consistent with studies in mice, where *star* loss-of-function reduces GC levels but does not change sex hormone levels in prepubescent pups (Caron et al., 1997). These results indicate that CRISPR-StAR is a specific approach to inhibit cortisol synthesis in larval zebrafish.

As an approach to selectively reduce GC levels, CRISPR-StAR offers several unique advantages. First, this approach can be readily implemented in any zebrafish laboratory. Cas9 and sgRNAs for *star* can be purchased from commercial vendors, and embryonic microinjection is one of the most commonly used methods in zebrafish laboratories. Additionally, CRISPR injection can be done in any fish line, thus removing the need for additional breeding to obtain the desired genetic background. Second, compared to using a germline *star* mutant, the CRISPR-StAR approach does not require genotyping individual animals. Simultaneous targeting of three exons in *star* results in efficient and consistent *star* gene knockout. This is critical for larval zebrafish, where hormone levels are low, and a large number of fish (6-10 fish per sample) is needed for ELISA assays. Lastly, CRISPR-StAR is non-invasive and does not require chemical treatments that may have off-target effects (Gutierrez-Triana et al., 2015; Mathias et al., 2014).

### Roles of zygotically produced GCs in the developing brain

GCs are known to regulate normal brain development, but the cellular mechanisms remain poorly understood. As the HPA/HPI axis matures, the embryo transitions from using maternally provided GCs to zygotically produced GCs, and circulating GC levels increase over time. In zebrafish, zygotic cortisol synthesis begins at 2-3 dpf and rises steeply after 4 dpf (Alsop and Vijayan, 2009b; Wilson et al., 2013). This trajectory mirrors the cortisol rise during the last trimester of human embryonic development (Pearson Murphy, 1982; Tan et al., 2026). In the brain, it has been shown that overexposure to GCs due to antenatal GC treatment can cause altered stress responses and increased risk for ADHD, anxiety, depression, and autism spectrum disorder (Duthie and Reynolds, 2013; Laugesen et al., 2025). Genetic studies have also shown that GC signaling mediates a cortisol-induced increase in locomotor activity (Faught et al., 2026), but how nascent baseline GC production affects early brain development is largely unknown.

In this study, we investigated how baseline GCs affect PCD in the brain. Previous research on the rat hippocampus has found that reducing baseline GCs with adrenectomy reduces cell death in early postnatal pups and increases cell death in adult animals, indicating a pro-survival role for GC signaling (Ábrahám et al., 2006). The effects of baseline GC in earlier stages and in other brain regions were unknown. Using CRISPR-StAR, we found that zygotic GCs promote PCD in the mesencephalon and rhombencephalon. In the telecephalon and diencephalon, reducing zygotic GCs does not affect PCD. These findings suggest that baseline GCs play a broader role in promoting PCD during the developmental period when the HPA/HPI axis becomes active.

We also investigated whether GC signaling mediates DSCAML1-dependent PCD. In previous work, we found that a loss-of-function mutation in *dscaml1* substantially increases baseline GCs while also reducing PCD in the brain, raising the possibility that developmental elevation in GCs may inhibit PCD. We found that reducing baseline cortisol by CRISPR-StAR did not rescue the PCD phenotype in *dscaml1* mutants, which remained reduced compared with wild-type siblings. In addition, DSCAML1 and GCs affect PCD in distinct but overlapping brain regions. The diencephalon and mesencephalon require DSCAML1, whereas the mesencephalon and rhombencephalon require zygotic GCs. These results indicate that DSCAML1 and GC signaling promote PCD independently.

Consistent with the finding that PCD in the diencephalon is mediated through DSCAML1 rather than GCs, we find increased CRH neuron number in *dscaml1* mutants, compared to wild-type siblings. In contrast, CRH neuron number is unchanged in *star*^*KO*^ animals compared with controls. In *dscaml1* mutants, CRISPR-StAR increased CRH neuron number compared to injection controls, suggesting that the elevated cortisol in *dscaml1* mutants promotes CRH neuron cell death.

### Potential applications and limitations of the CRISPR-StAR approach

Stress axis dysregulation caused by genetic lesions or early-life stress is a topic of major interest due to its relevance to human psychiatric disorders (Bolton et al., 2019; Eachus et al., 2017; Leggieri et al., 2025). In zebrafish, many early-life stress models have been developed, with some focusing on stressor exposure and others on cortisol elevation (Castillo-Ramírez et al., 2024; Chin et al., 2022; Choi et al., 2024; Eachus et al., 2024). Applying CRISPR-StAR will help distinguish hormonal versus nonhormonal effects.

The CRISPR-StAR approach also has limitations that are important to consider. Because CRISPR-mediated gene editing is irreversible, long-term and adult-stage analysis will require supplementation with GCs to maintain GC-mediated homeostatic functions such as osmotic regulation. Additionally, while circadian changes in cortisol are less pronounced in larvae before 4-5 dpf (Yeh, 2015), CRISPR-StAR may perturb behavior and physiological processes that depend on the circadian cycle (Dekens et al., 2003; Elbaz et al., 2013).

## ACKNOWLEDGEMENTS

This work was supported by funding from the Commonwealth Health Research Board Grant (#208-06-21 to Y.A.P.), the National Institutes of Health (R01MH131820 to Y.A.P. and T32OD028239 to M.R.B.), and Virginia Tech. We thank the animal care staff at Virginia Tech for animal husbandry. We also thank Drs. Amo, Moore, and Morozov for helpful comments on the manuscript.

## CONFLICT OF INTEREST STATEMENT

The authors declare no conflicts of interest.

## DATA AVAILABILITY STATEMENT

Experimental data supporting the findings from the study are available upon reasonable request from the corresponding author.

## ORCID

## Notes

### Competing Interest Statement

The authors have declared no competing interest.

