## Supplementary file 1 for "Determining the Effects of Baseline Cortisol on Developmental Cell Death by Targeted Inhibition of Nascent Glucocorticoid Synthesis"

### Cortisol ELISA Assay Protocol

After collecting eggs from breeding tanks, pre separate the eggs into 40 embryos per dish (30ml of E3 per petri dish), and make sure there are at least 30 live larvae per dish. Keep fish on light background during raising.

#### Sample collection (Can be done across multiple days depending on exp design)

1. Foremost, test all the tubes and pipette/pipette tips in a small amount of ethyl acetate for compatibility before collecting fish into the tubes. Certain brands of pipettes/tubes could melt in ethyl acetate.
2. Prepare two buckets: a bucket of ice and a bucket of dry ice. Place a copper tube block in the dry ice.
3. Prepare ice-cold E3 by keeping a bottle of E3 in the fridge overnight, and the next day place it in a bucket of ice at least 10 minutes before use. The amount depends on the number of dishes of fish that need to be numbed.
4. Have a 6-well or multiple 6-well plate(s) ready on ice. Fill each well half full with ice-cold E3 and keep on ice, or fill the wells 15 minutes before the experiment and place at −20 °C, then move to ice when needed. Immerse the mesh trays in the wells and make sure it is permeabilizing properly.
5. Keep collection tubes (use 1.5 mL tubes) in the copper block on dry ice, with caps labeled and arranged in the order of the samples.
6. After stress treatments/when fish are ready to be numbed, pick the mesh tray on top of a waste beaker and pour the larvae in the petri dish into the mesh tray, then immediately put back into the cold wells. Use a squirt bottle or glass transfer pipette to remove the larvae that are stuck on the dish into the mesh tray. As shown here:

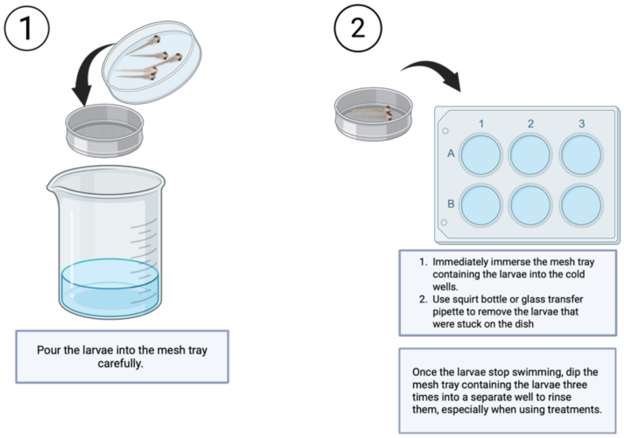


7. Quickly pick 10 larvae or single larva with a glass transfer pipette into the pre-chilled 1.5 mL tubes on dry ice. Remove excess E3, leaving no more than ~25 µL along with larvae. I currently do single larva per a tube due to genotyping purposes. (Make sure to add a small piece of ice into the wells containing the larvae to keep the water cold while collecting the larvae.)
8. Flash freeze the samples in a dry ice bath by placing the tubes back into the cold copper block. Then, store the tubes at −80 °C until the day of ELISA processing.

#### Cortisol extraction from larvae (Needs 1 full day)

1. Prepare ice-cold 1X PBS by placing it in an ice bucket at least 1 hour before use.
2. Thaw samples from −80°C on ice. If processing many samples, work with only 3 tubes at a time and keep the remaining tubes in the freezer (−20°C). After processing, return tubes to the freezer and select another 3 random samples.
3. Add 150 µL 1x PBS to each tube after thawing, then homogenize for 1 minute using a handheld homogenizer and pestle. Use a new pestle for each sample. If I have more than one larva per sample, I try to homogenize longer. For example, if I am using 10 or 18 larvae per tube, I add 250 ul of 1x PBS and homogenize for 5 minutes and then add 650 ul 1x PBS. Centrifuge briefly (~5 seconds).
4. If genotyping individual fish, remove 50 µL and transfer it into the corresponding PCR tube for later genotyping. If pooling fish, dedicate 10 whole larvae for genotyping, perform HotSHOT on each larva individually, and genotype for the gene of interest.
5. Return samples to the freezer as described in Step 2 and continue processing 3 tubes at a time. Homogenized samples can be stored at −80°C until cortisol extraction.
6. On the day of extraction, if samples were collected as individual fish, combine homogenates from six fish into a single tube before proceeding. For both individual-fish homogenates and samples collected as pools of fish, transfer the homogenized sample into a 2.5 mL tube to ensure sufficient space for extraction. Add 700 µL ethyl acetate, vortex for 30 seconds to 1 minute at maximum speed, and keep on ice until all samples are ready for high-speed centrifugation.
7. Separate phases by centrifuging at 3000–5000 × g (≈5000 rpm) for 5 minutes, ideally at 4°C.
8. Carefully transfer the organic (upper) layer to a new 1.5 mL tube using fresh pipette tips for each sample. Repeat extraction 1–2 additional times to maximize cortisol recovery:
    1. First extraction: 700 µL
    2. Second and third extractions: 350 µL each
9. Store the aqueous layer at −80°C for future use if needed.
10. Evaporate the organic solvent using a speed vacuum concentrator for 30–40 minutes at medium heat (30–43°C, depending on instrument settings). Extend time if necessary. Ensure no residual liquid remains, as leftover solvent can interfere with ELISA.
11. Reconstitute precipitant containing cortisol in 220 ul assay buffer provided, prepare buffer according to Cortisol ELISA kit instructions.
12. If using samples immediately, keep at room temperature, first vortex at maximum speed and spin down, then vortex using a thermomixer at 1200 rpm for 5 minutes, followed by a brief spin. If not used immediately, store at −20 °C. Upon use, thaw, vortex for 5 minutes at 1200 rpm, and spin down for 5 seconds. Best to run the assay the same day or next day of cortisol extraction to avoid duplicate variations and loss of cortisol.
13. Use 50ul of the reconstituted cortisol for ELISA following the ELISA kit. When making a second dilution, add the reconstituted cortisol to ELISA buffer at desired dilution (1:5, or 1:10), make sure to vortex thoroughly to mix, then spin down for 5 sec. Repeat expelling can’t mix cortisol and ELISA buffer thoroughly when ELISA buffer is at a low temperature or when too much cortisol is clogging the pipette tips.
