## Supplementary file 2 for "Determining the Effects of Baseline Cortisol on Developmental Cell Death by Targeted Inhibition of Nascent Glucocorticoid Synthesis"

### CRISPR Injections

1. Follow V3 protocol by Kroll et al. https://www.protocols.io/view/f0-knockout-single-gene-5qpvo52wdl4o/v3

2. Keep the sgRNAs and Cas9 on dry ice until use.
3. In a separate tube for each of the three target exons, combine 1 µL of the exon-specific sgRNA with 1 µL of Cas9 (61 µM stock). The total volume is 2 µL per tube.
4. Incubate each mixture at 37 °C for 5 minutes.
5. Pool the three mixtures in one tube for a total volume of 6 µL.
6. Add 6 µL of nuclease-free water to dilute the pooled mixture 1:1, bringing the final volume to 12 µL.
7. Briefly spin down the diluted mixture.
8. At the 1-cell stage, inject 2 nL of the diluted *star* Cas9–sgRNA mixture and 1 nL of the mCherry preparation per embryo.

| sgRNA | Sequence |
| --- | --- |
| Exon 3 | GCCCTTGTTGCACATAGCAC |
| Exon 5 | TGTCCGTCATGCCAAGCGAA |
| Exon 6 | GGTTGCTCAGTTTAGACCTA |
| mCherry | GGAGCCGTACATGAACTGAG |

9. Follow the protocols below for star amplification and sequencing. We have validated exon 3 for assessing editing efficiency, so sequencing all targeted exons is not required.

### Exon 3 PCR Protocol

| Reagents | Volume (ul) |
| --- | --- |
| PCRBIO Taq (17-202,Genesee Scientific) | 10 |
| H2O | 7 |
| 10 µM Primer | 2 |
| DNA | 1 |

#### Primer information:

| | |
| --- | --- |
| StAR3_F | TGAGTCATGCCCGATTTACCTTAGC |
| StAR3_R | TCCAATGCCAGGCAGGACTTTACTC |

#### Thermocycler Settings:

3:00 @ 95ºC<br>
0:30 @ 95ºC<br>
0:30 @ 55ºC 35× cycles<br>
0:45 @ 72ºC<br>
5:00 @ 72ºC<br>
4ºC hold

#### Gel

1. Load 7 ul of the 20 ul PCR rxn
2. Check if exon 3 amplified at 646 bp
3. Choose amplified samples for DNA clean and concentrator step

#### DNA Clean and Concentrator 5 (Zymo)

1. Add 65 ul DNA binding buffer (5:1 and 13 x 5 = 65) to the 13 ul PCR rxn tubes
2. Centrifuge at 10,000
3. Discard flow through
4. Add 200 ul wash buffer and centrifuge for 30 second
5. Repeat wash step one more time
6. Add 15 ul nuclease free water
7. Incubate at room temperature for one hour
8. Transfer column to 1.5 ml microcentrifuge tube
9. Centrifuge for 30 seconds

#### Primer Information

| | |
|---|---|
| StAR3_Seq | TAGGATGTCAGAGAACTGATCA |

- Dilute to 5 µM for sequencing

### Exon 5 PCR Protocol

| Reagents | Volume (ul) |
| --- | --- |
| PCRBIO Taq (17-202,Genesee Scientific) | 10 |
| H2O | 6.4 |
| 5 µM Primer | 1.6 |
| DNA | 2 |

**Primer information:**

| | |
| --- | --- |
| StAR5_F | ACCCCAATGTCAAGCAAGTC |
| StAR5_R | AACTACCCTAACCTGCCTGG |

Expected Band: 693 bp

**Thermocycler Settings:**
5:00 @ 95ºC
0:30 @ 95ºC
0:30 @ 62ºC 34× cycles
0:45 @ 72ºC
5:00 @ 72ºC
4ºC hold

**Sequencing Primer Information:**

| | |
| --- | --- |
| StAR5_Seq | GTCAAGCAAGTCAAGGTGGG |

- Dilute to 5 µM for sequencing

### Exon 6 PCR Protocol

| Reagents | Volume (ul) |
| --- | --- |
| PCRBIO Taq (17-202,Genesee Scientific) | 10 |
| H2O | 6.4 |
| 5 µM Primer | 1.6 |
| DNA | 2 |

**Primer information:**

| | |
| --- | --- |
| StAR6_F | GCTTAAAGGGGCTAATACTTTTGAC |
| StAR6_R | AAACCAGTATTAGAAATGACACCCA |

**Thermocycler Settings:**

5:00 @ 95ºC
0:30 @ 95ºC
0:30 @ 60ºC 36× cycles
0:45 @ 72ºC
5:00 @ 72ºC
4ºC hold

**Sequencing Primer Information:**

| | |
| --- | --- |
| StAR6_Seq | accagtattagaaatgacaccca |

- Dilute to 5 µM for sequencing
